# Characterization and application of *nrf2* mutants and redox sensors to study oxidative stress in retinal photoreceptors

**DOI:** 10.64898/2026.12.14.773941

**Authors:** Alanna R. Sullivan, Eric M. Clark, Brian A. Link

## Abstract

Oxidative stress has been identified as a factor in various retinal degenerations. Nrf2, an antioxidant transcriptional regulator, has been highlighted as an attractive therapeutic for alleviating oxidative stress within the retina. However, knowledge of specific oxidative stress response mechanisms involved in photoreceptor redox homeostasis is limited. In this study we established zebrafish *nrf2b* and *nrf2a*; *nrf2b* double mutants and developed redox biosensor lines, roGFP2-Orp1 and Grx1-roGFP2, for rod and cone photoreceptors. The *nrf2b* and *nrf2a; nrf2b* double mutants showed light-sensitive and age-dependent photoreceptor degeneration. Using the redox biosensors, rod and cone photoreceptors displayed divergent temporal and dose-dependent responses to oxidative stress conditions. Finally, these tools were applied to a cone photoreceptor degenerative disease model, *pde6c* mutants, and identified a *nrf2*-dependent elevated oxidative state in cones, but not rods, and exacerbated loss of photoreceptors. Overall, the tools and results of this study provide new, effective strategies to study oxidative stress within zebrafish rod and cone photoreceptors during normal aging and in disease models.

**Summary Statement:** Zebrafish *nrf2* mutant models and photoreceptor redox biosensors were established and characterized in zebrafish. In utilizing these tools, the role of oxidative stress in *pde6c* mutant photoreceptor degeneration was identified.

## Introduction

Oxidative stress occurs when reactive oxygen species (ROS) production exceeds detoxification capacity, which disrupts redox homeostasis and causes cellular damage (Domènech and Marfany, 2020). NF-E2-related factor 2 (Nfe2l2 or more commonly Nrf2) is a multifunctional transcription regulator that is expressed in various organs and cell types (Itoh et al.,1997; Rangasamy et al., 2005; Lee et al., 2003; Heurtaux et al., 2022). In oxidative stress conditions, Nrf2 protein is stabilized and enters the nucleus to bind antioxidant response elements (ARE) to upregulate antioxidant gene transcription. Target genes encode enzymes involved in the synthesis, utilization, and recycling of reduced glutathione (GSH), and detoxifying enzymes like NAD(P)H:quinone oxidoreductase1 (NQO1) and heme oxygenase-1 (HMOX1) (Zgorzynska et al., 2021), among others. Antioxidants neutralize ROS into recyclable molecules, shifting redox conditions back to homeostatic levels (Domènech and Marfany, 2020).

Oxidative stress underlies the pathology of many diseases, including various retinopathies (Buendia et al., 2016; Akter et al., 2026; Nishimura et al., 2017; Digaleh et al., 2013). Due to high metabolic demand, the retina experiences greater oxidative stress compared to other tissues (Ames et al., 1992). Indeed, deletion of *nrf2* in multiple mouse models of retinal dystrophies has been used to characterize the contributions of oxidative stress in the pathologies (Rowan et al., 2020; Zhao et al., 2011; Wang et al., 2019). However, while rodent models have deep experimental infrastructure and have contributed greatly to our understanding of human retinal dystrophies, many gene deletion models in rodents do not accurately phenocopy human pathology, particularly those that involve photoreceptor loss (Brennenstuhl et al., 2015; El-Amraoui et al., 1996; Angueyra et al., 2018). With this limitation in models, and that oxidative stress is an attractive therapeutic target for human retinal disease (Wang et al., 2020; Wu et al., 2021; Bellezza, 2018; Nakagami et al., 2016; Clinical Trial #NCT05537220), we sought to develop experimental tools in zebrafish to characterize oxidative stress in both rod and cone photoreceptor neurons.

Zebrafish are an important model for various neurodegenerative diseases, especially those in the visual system, as their retinas share many features similar to those of humans (Angueyra & Kindt, 2018; Richardson et al., 2017; Noel et al., 2021). In zebrafish it was discovered that Nrf2a and Nrf2b proteins share highly conserved functional domains, including KEAP1 interactions and DNA binding domains (Timme-Laragy et al., 2012). Using microarray analysis following a morpholino-mediated knockdown approach, Timme-Laragy et al. (2012) determined that, at 52 hours post fertilization (hpf), Nrf2a and Nrf2b regulate distinct yet partially overlapping gene sets (20-30%), suggesting each paralog has distinct functions.

Since the discovery of *nrf2b*, only one mutant model has been generated and was studied under the context of unfolded protein responses in neuronal progenitor cells of zebrafish (Jin et al., 2022). Jin et al. discovered that Nrf2b, but not Nrf2a, regulates p53 and Perk-mediated cell apoptosis, consistent with the findings of Timme-Laragy et al. that each *nrf2* paralog has specific regulatory processes within different cell types (2012). Several *nrf2a* mutant lines were generated prior to the identification of *nrf2b* (Xu et al., 2023; Gillotay et al., 2026; Nguyen et al., 2025; Kobayashi et al., 2002). The most common being a loss-of-function point mutation allele, *nrf2a^fh318^*, which was found unable to bind to ARE sites and demonstrated complete loss of transcriptional activity, similar to NRF2 -/- mice (Itoh et al., 1997; Mukaigasa et al., 2012), and was comparability nonfunctional to a *nrf2a* knockout model (Wananabe et al., 2022). As of yet, no published work has characterized a *nrf2a; nrf2b* double mutant zebrafish model.

In the current study, we generate and utilize *nrf2a; nrf2b* double mutant zebrafish to study photoreceptor maintenance as it relates to oxidative stress. Current techniques used to measure oxidative stress, such as DHE and DCFDA fluorescent dyes, have been criticized for being non-specific and unable to detect dynamic changes in redox state (Wardman, 2007; Roma et al., 2018; Dikalov & Harrison, 2014). Furthermore, such dyes are not conducive to fixed tissue, which is commonly required to characterize adult photoreceptors. To address these limits and gain knowledge of oxidative stress conditions in rod and cone photoreceptors, we developed zebrafish transgenic lines that express different versions of redox sensitive Green Fluorescent Proteins (roGFP2; Dooley et al., 2004) in either rod or cone photoreceptors. Genetically encoded roGFP2 enables specific, quantitative measurement of relative redox state by either dynamic live imaging *in vivo* or in fixed tissue (Roma et al., 2018; Albrecht et al., 2011; Sugano et al., 2020). RoGFP2 sensors rapidly and reversibly equilibrate with specific redox couplers and provide a ratiometric readout of oxidative state. In a prior study, the roGFP2 reporters were used to measure hydrogen peroxide (H_2_O_2_) levels and glutathione (GSH) redox potential (E_GSH_) in zebrafish myocardial tissue using Orp1 and Grx1 couplers respectively. Thus, roGFP2-Orp1 and Grx1-roGFP2 transgenes were generated and applied to cone and rod photoreceptor promoters to capture *in vivo* H_2_O_2_ and E_GSH_ readouts in zebrafish.

In this study, we developed *nrf2b* single and *nrf2a; nrf2b* double mutant zebrafish models exhibiting retinal degeneration. Loss of either or both genes impaired antioxidant responses to light stress, but significant photoreceptor death was observed in *nrf2b* single and double mutants, but not *nrf2a* single mutants. Both *nrf2b* single and *nrf2a; nrf2b* double mutants exhibited age-dependent photoreceptor loss at 18 months post fertilization (mpf). Additionally, we established a quantitative assay using antioxidant pathway-specific roGFP2 biosensors to assess photoreceptor oxidative stress in *nrf2b* mutant and light stress conditions. Applying these tools to *pde6c* mutants revealed increased cone oxidative stress and photoreceptor death following light stress and *nrf2b* loss compared to *pde6c* mutants alone. Together, our mutant models and photoreceptor redox biosensors provide valuable tools for studying Nrf2-ARE signaling in zebrafish photoreceptor biology.

## Results

### Establishment of nrf2a; nrf2b double mutant model in zebrafish

To develop a *nrf2a; nrf2b* double mutant model, 73% of the coding sequence for *nrf2b* was deleted through a two guideRNA (gRNA) CRISPR-Cas9 strategy. Specifically, one gRNA targeted a region of exon 2 and another gRNA targeted the DNA binding domain in exon 4 (Fig. S1A). The *nrf2b* mutants generated were bred with an established *nrf2a* point mutation line, *nrf2a^fh318^* (Mukaigasa et al., 2012). The double homozygous mutant offspring were confirmed with Sanger sequencing and PCR respectively (Fig. S1B-C).

### nrf2a; nrf2b double mutant photoreceptors are sensitive to bright light stress

Bright light exposure has been shown to induce oxidative stress in photoreceptors (Cheng et al., 2021; Ohira et al., 2003; García-Arroyo et al., 2023; Nagar et al., 2017; Roehlecke et al., 2013; Saito et al., 2016). For example, when cone photoreceptor cells received bright blue light exposure, there was a moderate increase in ROS levels and Nrf2 targeted antioxidant gene expression (Chen et al., 2017). If Nrf2 is under-expressed or dysfunctional during light stress conditions, photoreceptor survival is compromised. When NRF2 was knocked down in cone photoreceptor cells and exposed to blue light, there was a significant increase in cell death that correlated to an increase in ROS production compared to Nrf2-deficent cells that had not been light stressed (Chen et al., 2017).

To determine if similar sensitivities occur in our *nrf2a; nrf2b* double mutant model, zebrafish larvae were exposed to constant, bright white light (3500 lux) or kept in standard light conditions from 5-8 days post fertilization (dpf) (Fig. 1A). Under standard conditions, photoreceptors appeared normal without changes to morphology or survival in all genotypes (wild-type, *nrf2a* and *nrf2b* single mutants, and double mutant larvae) (Fig. 1B). Under light stress conditions, however, *nrf2b* mutants and the double mutant larvae showed elevated photoreceptor death (p <0.05, n=12) (Fig. 1C). In contrast, wild-type and *nrf2a* mutant photoreceptors were refractive to light stress, although there was a trend towards increased pyknosis in the *nrf2a* mutants (Fig. 1C). It was determined that the *nrf2b* heterozygous mutants showed no significant cell loss when exposed to light stress, similar to wildtype fish, which verifies that the *nrf2b* mutant does not have a dominant negative effect nor haploinsufficiency in this assay (Fig. S2). Interestingly, the magnitude of photoreceptor degeneration was significantly greater in the *nrf2a; nrf2b* double mutants as compared to the *nrf2b* mutants alone.

**Figure 1.**
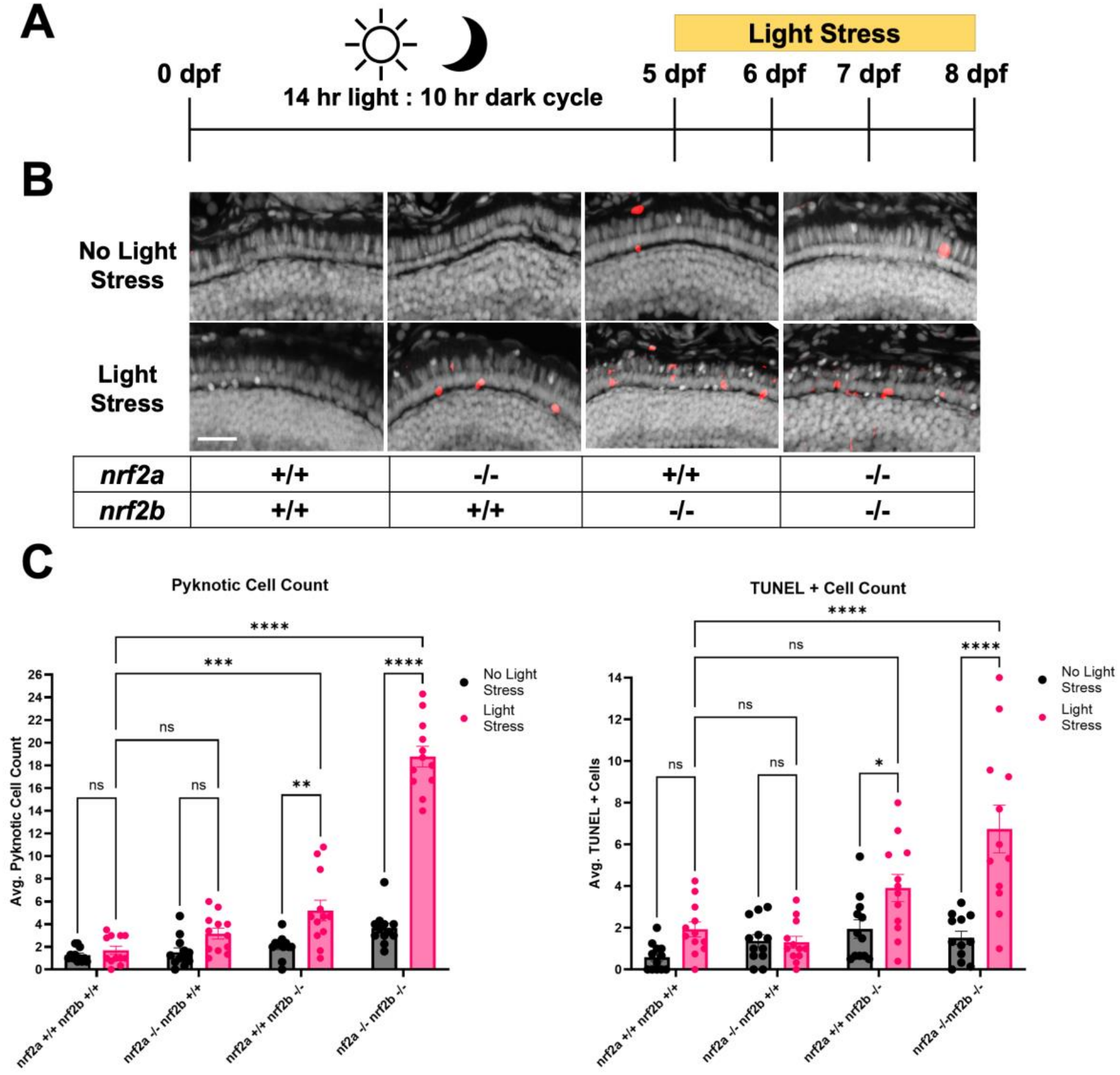
Retinal cell death analysis in *nrf2a*/*nrf2b* single, double mutant and wildtype fish in light stress conditions. A) Timeline of light stress assay. At 5 days post fertilization (dpf), fish were put in normal light (150 lux) or light stress (3,500 lux) for 3 days. B) Representative images of overlayed TUNEL (red) and Hoechst (grey) stained retinal sections (8dpf). Scale Bar: 10 µm. C) Cell death quantification from pyknotic cell and TUNEL positive cell counts in the outer nuclear layer (n=4 samples per experimental group, 3 biological replicates) were tested for significance using two-way ANOVAs (p < 0.05).

### nrf2a and nrf2b mutants lose regulation of downstream antioxidant genes

Given that light stress assays have been shown to induce both ROS and NRF2-driven antioxidant gene expression in mammalian models, we investigated whether zebrafish orthologs of *nrf2a* and *nrf2b* are also required to regulate genes induced by light stress (Chen et al., 2017; Cheng et al., 2021; Ohira et al., 2003). Following the same light stress assay timeline as Fig. 1A, mRNA levels were measured by a qPCR for an array of Nrf2 target genes (*gclc*, *nqo1*, *hmox1a*) which have been reported to be induced by oxidative stress in zebrafish (Cho et al., 2005; Wei et al., 2011; Xu et al., 2015). Following light stress, the expression of all three target genes was increased in wildtype fish (p < 0.05, n=10) (Fig. 2). However, in *nrf2a* and *nrf2b* single, and double mutant fish the canonical oxidative stress-response genes were unchanged, indicating the conserved role of both zebrafish *nrf2* orthologs in target gene induction (p > 0.05, n=5 for single mutants, n = 10 for double mutants).

**Figure 2.**
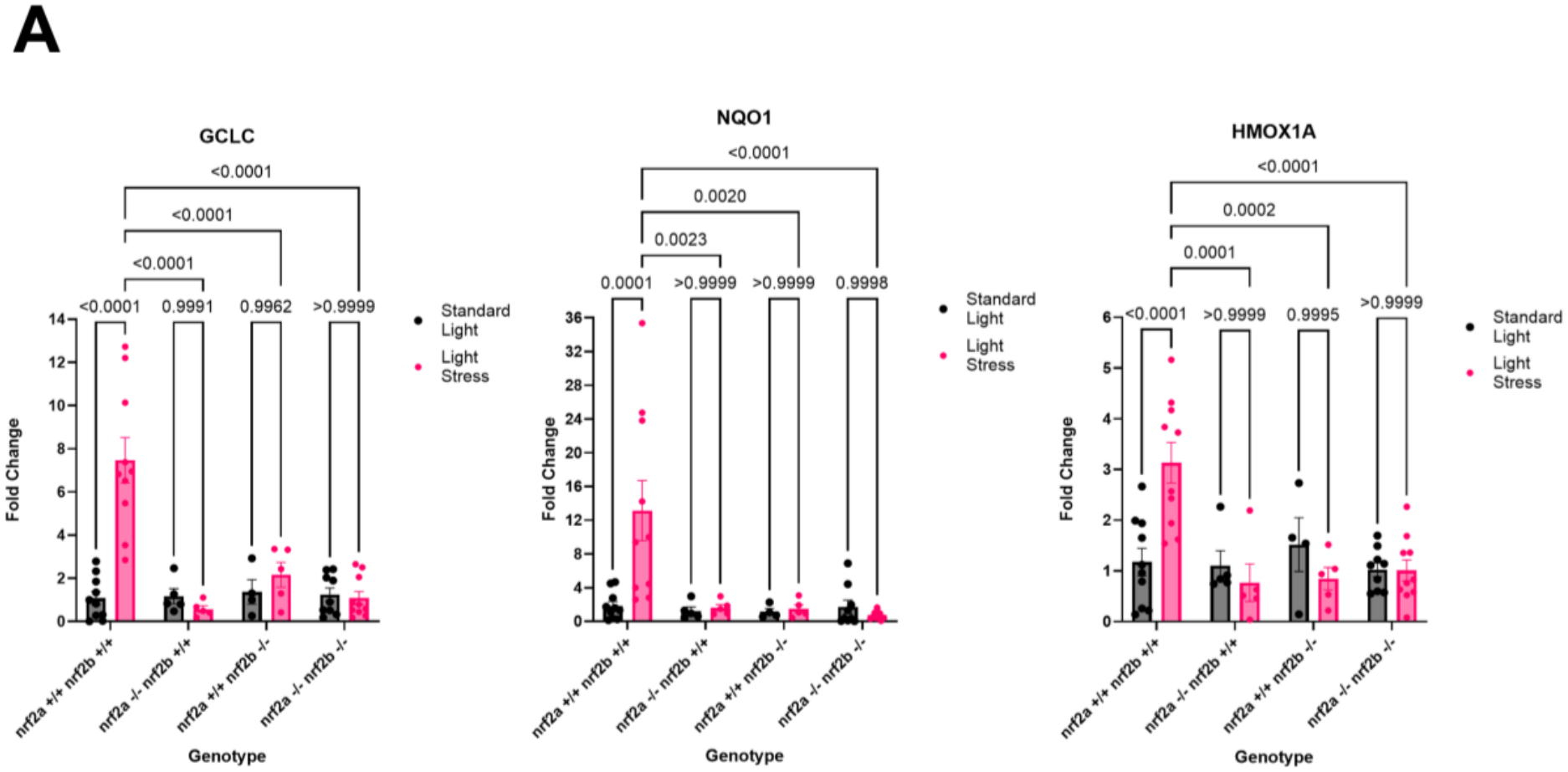
qPCR analysis of nrf2 target gene expression in *nrf2a* / *nrf2b* single, double mutant and wildtype fish in LDA conditions. *nrf2* target genes from left to right: *gclc*, *nqo1*, and *hmox1a*. All data points represent individual samples ± SEM (n = 10 replicates for wildtype and double mutants, n= 5 for *nrf2a* and *nrf2b* single mutants, 3 sets of larval eyes per sample). Fold changes were calculated using ΔCt analysis and tested for significance using two-way ANOVAs ( p < 0.05).

### Detection of redox dynamics in zebrafish photoreceptors using transgenic roGFP2 biosensors

In this study two different roGFP2 transgenes were used, fused with either a glutathione catalyst, Grx1, or a peroxiredoxin, Orp1. Each transgene was driven with rod and cone specific promoters, *rho* and *gnat2*, respectively. This allowed a quantitative measurement of relative redox states within each photoreceptor cell type. As an antioxidant, GSH reduces ROS, converts to GSSG and, with less GSH content, Grx1 activates to convert GSSG back to GSH, which oxidates/excites roGFP2. Orp1 can reduce H_2_O_2_ by oxidating roGFP2, resulting in increased excitability. Thus, Grx1-roGFP2 will report the glutathione redox potential (E_GSH_), which is the relative proportion of reduced versus oxidized forms of glutathione (GSH/GSSG). Similarly, roGFP2-Orp1 will measure activity of Orp1, which is representative of the rate of H_2_O_2_-mediated thiol reduction/oxidation (Meyer and Dick, 2010; Gutscher et al., 2009; Hanson et al., 2004). The roGFP2 plasmids generated and used to establish the transgenic lines described in this study are listed in Table 1.

**Table 1.** roGFP2 constructs generated.

| Plasmid Name | Aim / Targeted Cells |
|---|---|
| *rho*:roGFP2-Orp1 | Detect hydrogen peroxide levels within rod photoreceptors |
| *gnat2*:roGFP2-Orp1 | Detect hydrogen peroxide levels within cone photoreceptors. |
| *gnat2*:Grx1-roGFP2 | Detect glutathione redox potential within rod photoreceptors. |
| *rho*:Grx1-roGFP2 | Detect glutathione redox potential within cone photoreceptors. |

To validate the sensitivity of each roGFP2 reporter, 10-minute exposure to 20 mM H_2_O_2_ and 10 mM Menadione were used to selectively oxidize/excite roGFP2-Orp1 and Grx1-roGFP2 and lowered using a reducing agent, Dithiothreitol (DTT; 50 mM), in zebrafish larvae (Fig. 3; Fig. S3). Rod and cone roGFP2-Orp1 ratiometric levels were increased after hydrogen peroxide treatment, but not menadione (p > 0.05, n = 15), and then reduced after DTT treatment (p < 0.05, n = 15) (Fig. 3A-B’). Inversely, rod and cone Grx1-roGFP2 ratiometric levels were increased after menadione treatment, not hydrogen peroxide (p > 0.05, n = 15), and reduced after DTT treatment (p < 0.05, n = 15) (Fig. 3 C-D’). Data from this experiment is consistent with the previous studies showing the roGFP2 reporters can capture specific redox dynamics in cardiovascular tissues (Panieri et al., 2017).

**Figure 3.**
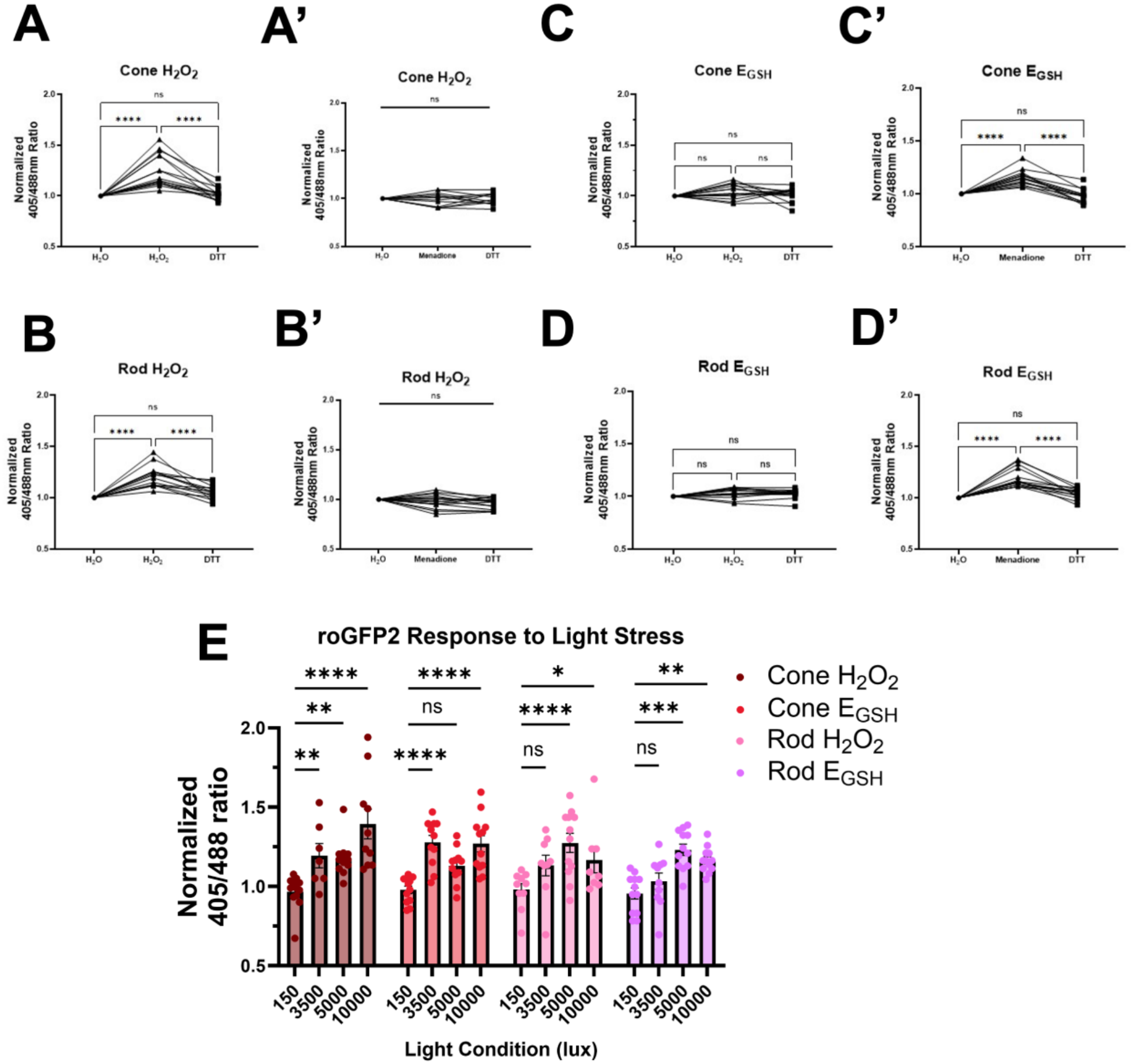
Oxidative dynamics and light stress response of photoreceptor roGFP2 redox biosensors. Prior to the experiment, the dish is filled with water as a control and imaged at the 0 minute timepoint. After taking the initial non-treated image, either H_2_O_2_ (20 mM) or Menadione (10 mM) were added and imaged again after 10 minutes of exposure. Then when the oxidizing agent is removed, 50 mM dithiothreitol (DTT) is added to once again be imaged 10 minutes later. A-B) Oxidative Dynamics of roGFP2-Orp1 reporters in rod and cone photoreceptors (6dpf) C-D) Oxidative Dynamics of roGFP2-Orp1 reporters in rod and cone photoreceptors (6dpf). Differences between treatments (6dpf, n= 5 fish, 3 biological replicates) was tested using one-way ANOVAs (p < 0.05). E) Photoreceptor roGFP2 response to various levels of light exposure. 6dpf zebrafish larvae were exposed to either no light stress (150 lux), or a mild (3,500 lux), moderate (5,000 lux) and high (10,000 lux) light exposure for six consecutive hours. Once completed, larvae are anesthetized and imaged for roGFP2 ratiometric expression. Differences between experimental groups (6dpf, n= 4-6, 2 biological replicates) were tested for significance using one-way ANOVA (p < 0.05).

In the next experiment, roGFP2 transgenic fish (6dpf) were exposed to different levels of light (3,500-10,000 lux) for 6 hours and compared to standard light conditions (150 lux) to determine the photoreceptor roGFP2 reporters dose dependent response to light stress (Fig. 3E). Across all four groups, after being exposed to 6 hours of bright light, roGFP2 levels increased, suggesting an elevation of oxidative stress activity (p < 0.05, n = 8-12). Overall, the rod and cone roGFP2 transgenes responded to progressive degrees of light intensity in a dose-dependent response, although the cone photoreceptor Grx1-roGFP2 reached saturation at 3500 lux and did not significantly increase with increasing levels of light (up to 10,000 lux). Through these experiments we validated the responsiveness of these photoreceptor redox reporters and confirmed that light stress alters the redox state in both rod and cone photoreceptors.

### Rod and cones show sensitivity to prolonged light stress with loss of nrf2b

Since the roGFP2 reporters are responsive to light stress and the *nrf2b* single mutant photoreceptors exhibited sensitivity to light stress, we next characterized the oxidative stress levels of rod versus cone photoreceptors in light-stressed *nrf2b* mutant fish. Timepoints were captured from zero to six hours to determine the rate in which ROS accumulate in the photoreceptors when exposed to light stress (3,500 lux) in *nrf2b* heterozygous and homozygous mutants. In *nrf2b* mutants, cone photoreceptors had a latent, but significant, increase in H_2_O_2_ and E_GSH_ levels, at 1 and 6 hours, compared to heterozygous controls (p < 0.05, n = 7-10) (Fig. 4A & 4D). In contrast, within 30 minutes of bright light exposure, *nrf2b* mutants had an increase in H_2_O_2_ and E_GSH_ levels in rod photoreceptors compared to *nrf2b* heterozygous fish (Fig. 4B & 4D). This significant increase was sustained at the 6 hour timepoint as well. Overall, with homozygous loss of *nrf2b*, rods and cone photoreceptors show elevated oxidative states to light stress as compared to heterozygous siblings; with rod photoreceptors having a lower temporal threshold to prolonged light stress compared to cones.

**Figure 4.**
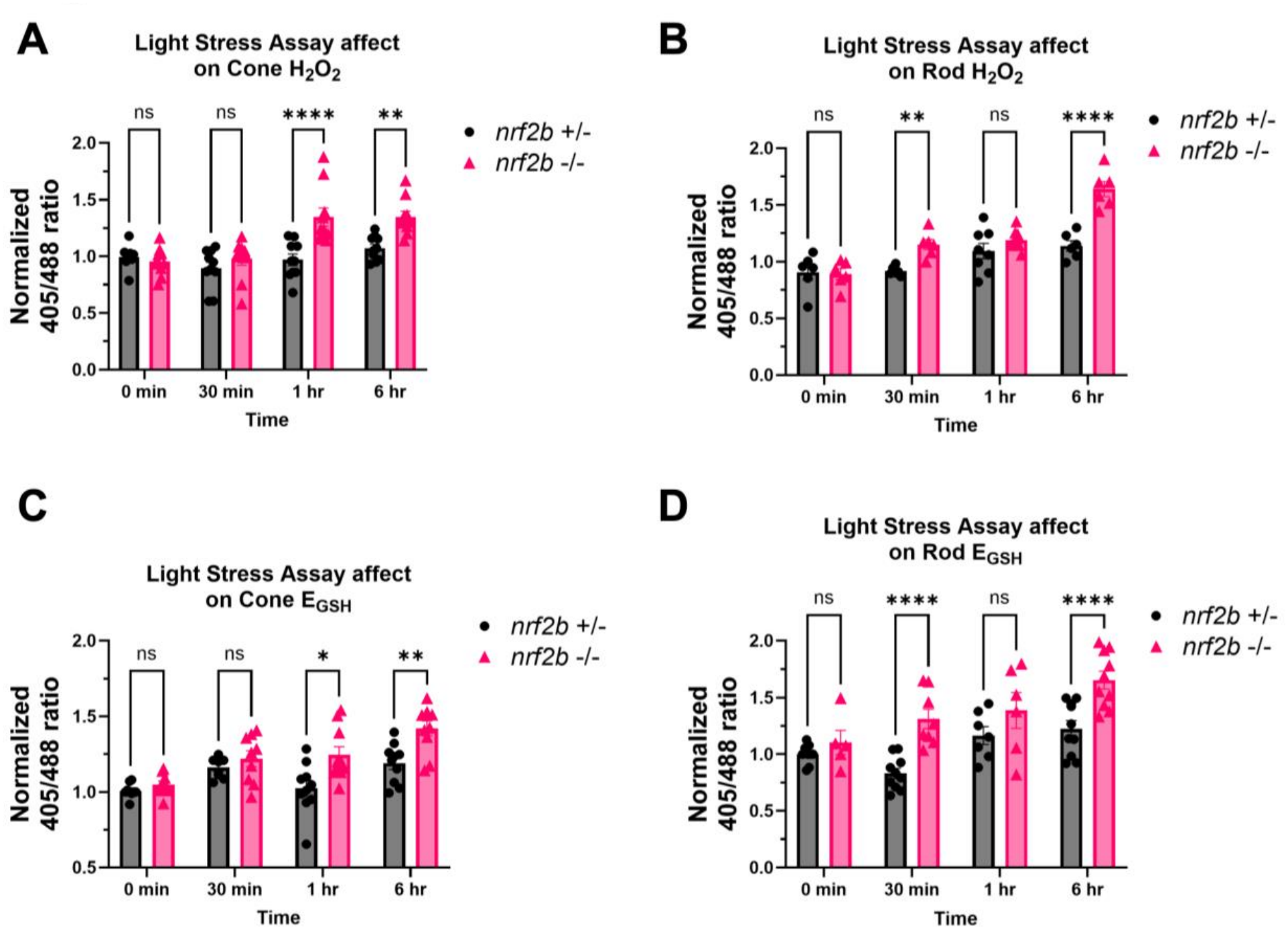
Measurement of photoreceptor redox levels in *nrf2b* heterozygous and homozygous mutant larvae in light stress conditions. Light Stress (3,500 lux) effect on roGFP2 expression in *nrf2b* +/- and *nrf2b* -/- larvae at 0 minutes, 30 minutes, 1 hour and 6 hours. A) *gnat2*:roGFP2-Orp1 B) *rho*:roGFP2-Orp1 C) *gnat2*:Grx1-roGFP2 D) *rho*:grx-roGFP2. Differences between experimental groups (6dpf, n= 3-5, 2 biological replicates) were tested for significance using two-way ANOVAs (p < 0.05).

### nrf2b mutants show age-dependent photoreceptor degeneration

Oxidative stress has been shown to be a major contributor to aging and age-related disease, including retinal dystrophies (Borkov et al., 2004; Bellezza, 2018). In addition, a decrease in Nrf2 was shown responsible for the significant decline in GSH in aging rats, and Nrf2-ARE pathway repression drives premature aging (Suh et al., 2004; Kubben et al., 2016). Thus, if Nrf2 is dysfunctional and antioxidant pathways are not properly regulated, there is an expected increase in oxidative stress that would exacerbate photoreceptor loss in aging fish compared to wildtype controls.

Optical Coherence Tomography (OCT) was used to observe cone photoreceptor packing arrangement of *nrf2a; nrf2b* double mutant and wildtype fish at different ages (6, 12, 18 mpf). In healthy zebrafish retinas, cone photoreceptors typically create a hexagonal or honeycomb-like mosaic, which becomes disorganized and irregular in aging and degenerative models (Huckenpahler, 2016; Noel et al., 2020; Huckenpahler, 2020). In the *en face* view of an OCT image, a custom analysis program was used to calculate the regularity in the mosaic patterning (Cooper et al., 2016). Three parameters were captured to measure mosaic regularity 1) Number of Neighbors Regularity (NoNR): Number of neighboring cells per one cell. 2) Inner Cell Distance Regularity (ICDR): distance between the center of one cell and another. 3) Voronoi Cell Area Regularity: amount of space one cell has within the mosaic. If the photoreceptor mosaic is significantly disrupted, it suggests cell loss or structural deterioration has occurred.

At 6mpf, there was no significant difference in mosaic patterning measurements between wildtype and double mutant fish. In 12 mpf, the ICDR and NoNR were reduced for the double mutant photoreceptor mosaic compared to wildtype fish (p < 0.05, n = 5) (Fig. 5A-B). At 18mpf, all photoreceptor mosaic regularity measurements were significantly lower in *nrf2a; nrf2b* double mutant fish compared to the wildtype (p < 0.05, n = 5) (Fig. 5A-B). At the 18mpf, *nrf2b* single mutants had disrupted photoreceptor patterning while *nrf2a* mutants maintained similar photoreceptor regularity as wild-type fish (p < 0.05, n = 5) (Fig. 5C-D).

**Figure 5.**
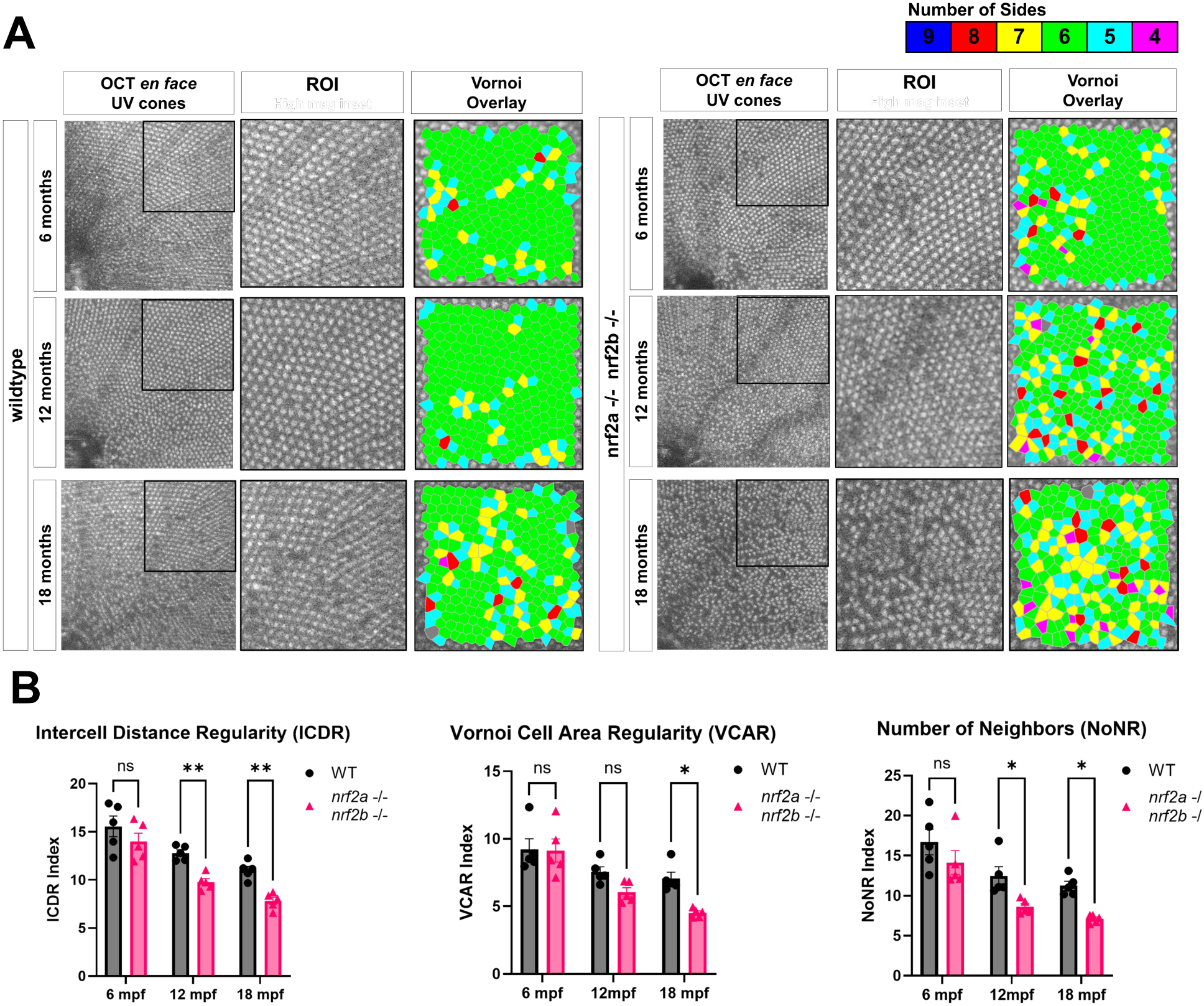
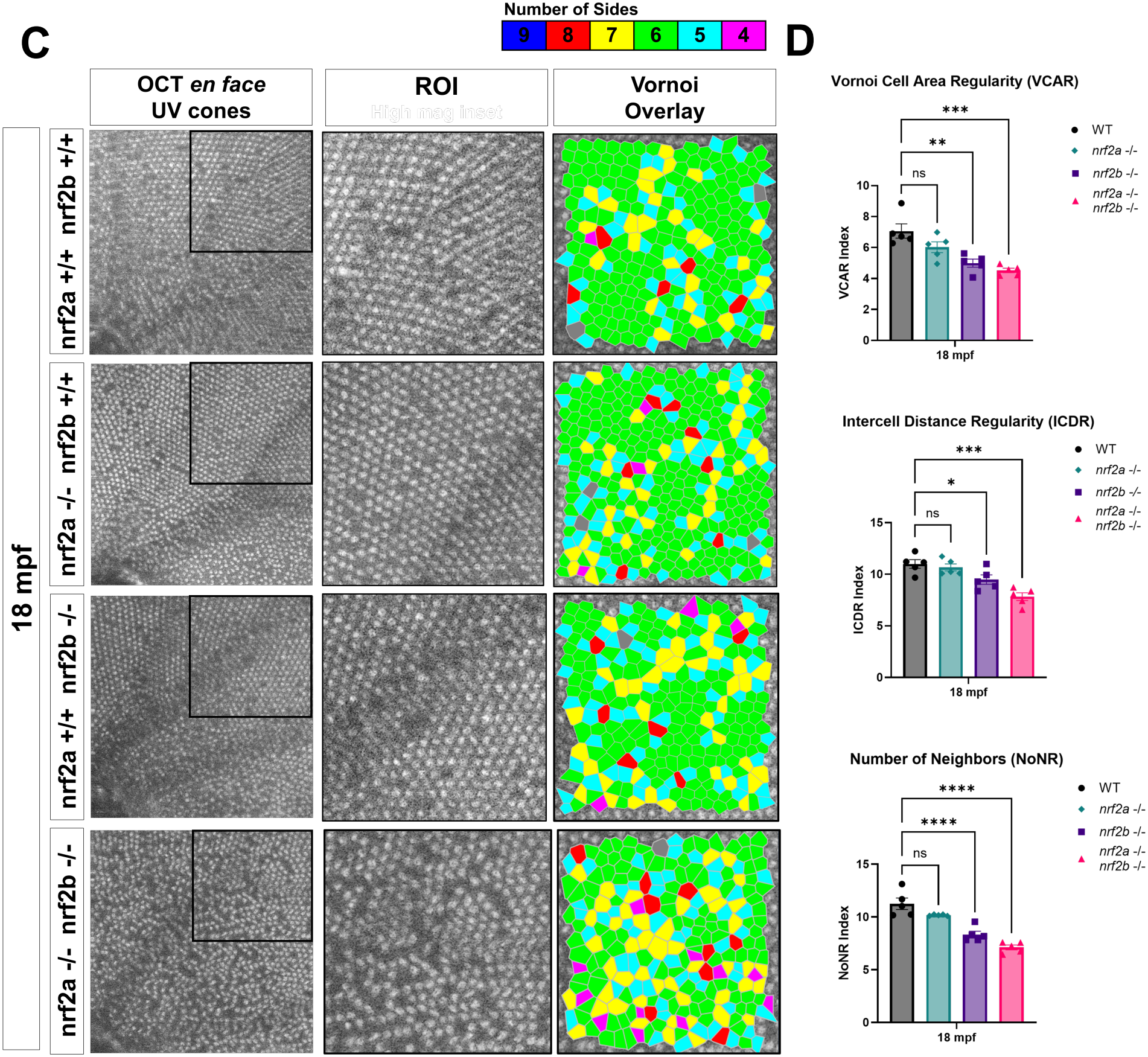
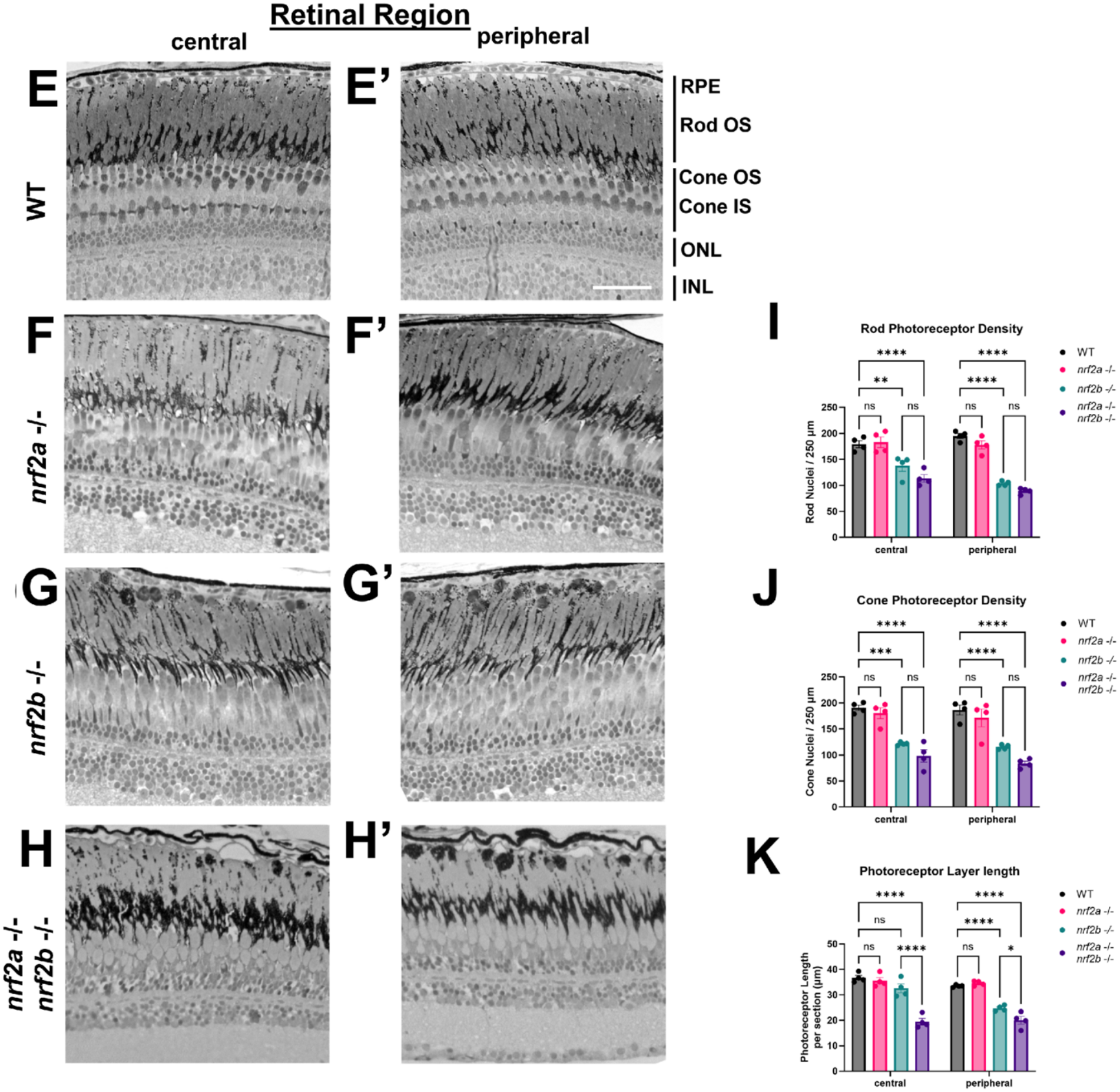
Optical Coherence Tomography images and histology of aged *nrf2a*/*nrf2b* single and double mutant fish. A) En face OCT images of 6, 12, and 18 mpf wildtype and *nrf2a*/*nrf2b* double mutant zebrafish. B) Quantification of photoreceptor mosaic regularity analysis from each age point: ICDR (top), VCAR (middle), and NoNR (bottom). Differences between experimental groups (n= 5) was tested for significance using two-way ANOVAs (p < 0.05). C) *En face* OCT images of 18 mpf of from top to bottom: wildtype, *nrf2a*, *nrf2b* single and double mutant zebrafish. D) Quantification of photoreceptor mosaic regularity analysis from 18 mpf: ICDR (top), VCAR (middle), and NoNR (bottom) Differences between experimental groups (n= 5) were tested for significance using two-way ANOVAs (p < 0.05). E-H’) Toluidine blue stained semi-thin (1 µm) sections of wildtype, *nrf2a* and *nrf2b* single mutant, and double mutant fish at 18mpf. Images of the central (E-H) and peripheral (E’-H’) regions of the retina. Scale bar: 50 µm. I-J) Rod and cone cell density. K) photoreceptor layer thickness. Differences between experimental groups (n= 4 eyes) were tested for significance using two-way ANOVAs (p < 0.05).

After OCT imaging, eye samples from each genotype were collected in preparation for plastic semi-thin sectioning and Toluidine blue staining. With light microscopy histology, gross morphology of retina was assessed, including photoreceptor cell density and photoreceptor outer segment length (Fig. 5E-H’). In both the central and peripheral regions of the retina, the *nrf2b* mutant and *nrf2a; nrf2b* double mutant fish showed a significant reduction in rod and cone cell density and photoreceptor outer segment length (p < 0.05, n = 4) (Fig. 5I-K). However, in the central retina the degenerative phenotype was more exacerbated in the double mutants compared to the *nrf2b* single mutant. Interestingly, double mutants displayed large melanosome-rich aggregates in the basal region of the retinal pigment epithelium (RPE) (Fig. H-H’), which suggests stress within the RPE (Datta et al., 2017; Doncheva et al., 2025). Overall, the *nrf2b* mutant and *nrf2a; nrf2b* double mutant models show an age-dependent loss of cone mosaic regularity and decrease in photoreceptor cell density compared to wildtype fish.

### Loss of nrf2b leads to cone-specific oxidative stress and enhanced loss of photoreceptors with disruption of pde6c

To address the role of *nrf2b* in a photoreceptor disease, we leveraged a zebrafish model for PDE6C-associated Achromatopsia. In both zebrafish and humans, cGMP phosphodiesterase 6c (*pde6c*) is specifically expressed in cone, but not rod photoreceptors. Zebrafish *pde6c* mutant animals have cone photoreceptor degeneration as early as 5 dpf with subsequent rod photoreceptor loss at later time points (Stearns et al., 2007; Nishiwaki et al. 2008; Saade et al., 2013; Lewis et al., 2010). This cone-rod dystrophy phenotype is comparable to human patients with PDE6C mutations (Daich Varela et al., 2020). However, the mechanism underlying photoreceptor degeneration and the effect of cone-specific PDE6C dysfunction on rod photoreceptors is unknown. Given the role of oxidative stress in other cone dystrophies, like Stargardt disease (Taubitz, et al., 2018), we hypothesize that *pde6c* dysfunction will increase ROS accumulation in rod and cone photoreceptors and redox imbalance will contribute to photoreceptor degeneration.

To test the role of oxidative stress in PDE6C pathology, 4 gRNAs were injected (listed in methods) into single-cell embryos (deemed crispants) that had either a *nrf2b* heterozygous or homozygous mutant background and expressed one of the four roGFP2 reporters. Uninjected embryos of each experimental group were used as controls. We predicted that, without *nrf2b* to activate downstream antioxidant pathways, ROS would accumulate, and the degenerative phenotype would be exacerbated compared to *pde6c* mutants alone. By 6dpf, *pde6c* crispants displayed photoreceptor cell death, with an increase in pyknotic and TUNEL positive cells and decrease in photoreceptor nuclei count compared to controls; which was exacerbated when combined with the *nrf2b* mutant (p < 0.05, n = 10) (Fig. 6A-B). Results from the roGFP2 reporters revealed that when both *pde6c* and *nrf2b* are disrupted, cone photoreceptor redox levels significantly increase compared to controls and *pde6c* crispants alone by 6 dpf (p < 0.05, n = 8) (Fig. 6C). However, redox levels in rod photoreceptors were not different between these genotypes (p < 0.05, n = 4) (Fig. 6C). This suggests that when cone photoreceptors are unable to break down cGMP due to *pde6c* deficiency, they experience *nrf2b*-dependent oxidative stress. A rod ‘bystander’ redox stress effect, however, was not detected with any of the roGFP2-based sensors, despite the fact that rods have been characterized to degenerate in this model (Stearns et al., 2007). Overall, when both *pde6c* and *nrf2b* are disrupted, cone photoreceptor, but not rods, have heightened oxidative stress levels and overall increase in photoreceptor loss compared to *pde6c* crispants alone.

**Figure 6.**
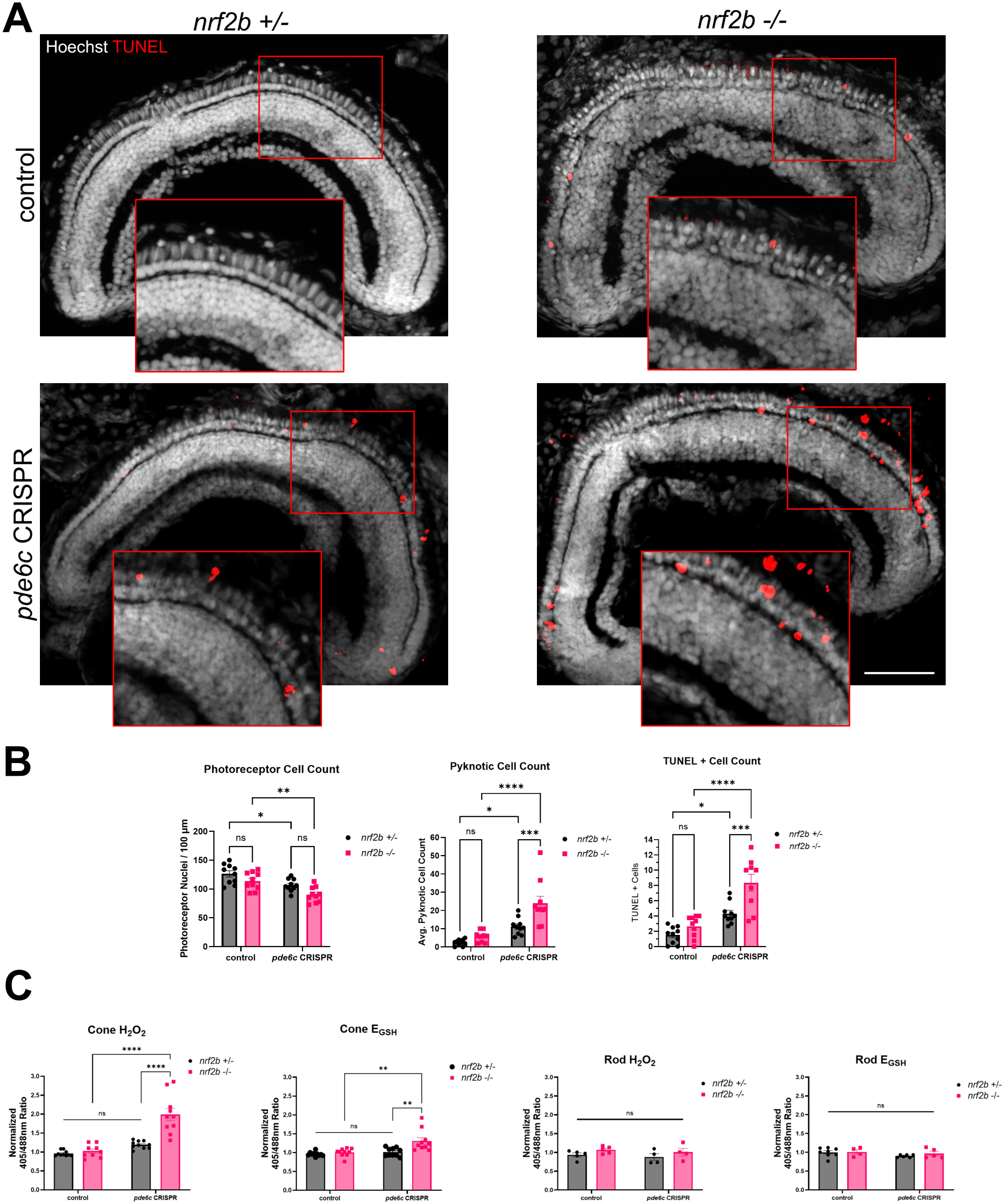
Loss of *nrf2b* in *pde6c* crispants leads to a significant increase in oxidative stress in cone photoreceptors and photoreceptor cell death. A) Representative cryosection images of 6 dpf *nrf2b* +/- and *nrf2b* -/- fish that are uninjected or injected with *pde6c* CRISPR gRNAs and stained with Hoechst (grey) and TUNEL (red). Scale Bar: 50 µm. B) Photoreceptor nuclei cell count quantification. Cell death quantification from pyknotic cell and TUNEL positive cell counts in the ONL (n = 5 per experimental group, 2 biological replicates) C) Ratiometric measurement of roGFP2 reporters in *nrf2b* +/- and *nrf2b* -/- fish with or without a *pde6c* CRISPR injection (cone roGFP2 probes: n=10; rod roGFP2 probes: n= 4-8). Differences between experimental groups were tested for significance using two-way ANOVAs (p < 0.05).

## Discussion

In this study, we developed models, *nrf2b* single and *nrf2a; nrf2b* double mutant zebrafish models and established photoreceptor-specific roGFP2 biosensor lines for quantitative, *in vivo* measurement of oxidative stress. We identified a previously uncharacterized role of Nrf2b in photoreceptor antioxidant defense, demonstrated by larval light stress assays and age studies. Second, we found that rods and cones exhibit distinct patterns of H_2_O_2_ and glutathione redox potential (E_GSH_) changes under light stress and temporal accumulation of ROS in *nrf2b* mutant fish. Finally, in *pde6c* crispants, Nrf2b loss increased oxidative stress in cones, but not rods, and exacerbated photoreceptor loss. Together, these findings establish novel tools for studying redox biology and reveal a previously unknown role of Nrf2b in retinal antioxidant defense.

### The role of Nrf2 in antioxidant regulation and photoreceptor health

As discussed, Nrf2 has been shown to protect photoreceptors from redox stress by upregulating transcription of target antioxidant genes in response to elevates ROS levels (Domènech & Marfany, 2020). However, the role zebrafish orthologs, Nrf2a and Nrf2b, have not been examined directly in the photoreceptors. Previously, *nrf2b* mRNA was more highly expressed development, whereas *nrf2a* expression was more robust in adult tissues (Timme-Laragy et al., 2012). Timme-Laragy et al. identified *nrf2b* as a repressor of gene expression in development, however their qPCR assays were in early development and did not look at tissue specific expression at later timepoints (2012). Surprisingly, although both mutant models fail to upregulate antioxidant genes, *Nrf2b* appears more critical than Nrf2a for photoreceptors in light stress conditions (Fig. 1 & Fig. 2). Albeit Nrf2a may potentially be more active in regulating stress-induced pathways not profiled in our assays.

### Utilization of roGFP2 transgenic reporters to study photoreceptor redox states

Common oxidant-sensitive fluorescent dyes, such as DCFDA and DHE, are irreversible, cannot be used on fixed tissue and lack cellular and ROS-type specificity (Wardman, 2007; Roma et al., 2018; Dikalov & Harrison, 2014). Improvements to redox sensitive GFPs (roGFPs) have addressed these limits (Albrecht et al., 2011; Gutscher et al., 2009; Panieri et al.,, 2017). In this study, we generated and validated rod and cone-driven Grx1-roGFP2 and roGFP2-Orp1 (Table 1) by examining their responses to oxidants, menadione and H_2_O_2_ treatment respectfully (Fig. 3A-D’). Overall, roGFP2-Orp1 and Grx1-roGFP2 transgenes provide a quantitative method to live-report antioxidant pathway activity and can be used to investigate antioxidant response dynamics in retinal pathologies. Interestingly, during validation studies (Fig 3) we found that in rod photoreceptors, glutathione redox potential (E_GSH_) and hydrogen peroxide levels reached a threshold after moderate light stress (5,000 lux) exposure. However, since the zebrafish larvae were 6dpf for this experiment, rod photoreceptors were still developing and may be less sensitive to ROS during this period (Morris & Fadool, 2005; Branchek & Bremiller, 1984).

Antioxidants responsible for reducing H_2_O_2,_ peroxiredoxin 3 and glutathione peroxidase 1, have been reported to be highly expressed in the inner segments of cone photoreceptors in primate retina (Moreira et al., 2009; Xiong et al., 2015). Elevated H_2_O_2_ in cone photoreceptors under oxidative stress conditions, as detected by *gnat2*:roGFP2-Orp1, align with evidence that cones generate substantial H_2_O_2_ and require antioxidants to regulate H_2_O_2_ levels (Fig. 3). Glutathione activity has been reported in rods and photoreceptors in general, but not in cones individually (Muna et al., 1989; Hsu et al., 1994; Marc & Cameron, 2001; Ohira et al., 2003; Azuma et al., 2022; Huster et al., 1998; Sánchez-Vallejo et al., 2016). For example, GSH has been shown to protect polyunsaturated fatty acids in rod outer segments liposomes from lipid peroxidation (Keys & Zimmerman, 1999). Although glutathione’s role in cones remains unclear, our data suggests increased glutathione redox pathway activity in cones during light stress compared to controls.

Previous studies suggest that Nrf2 loss disrupts light-stress induced antioxidant gene upregulation, which results in oxidative stress and cell death (Wang et al., 2019; Chen, 2017). To confirm this in *nrf2b* mutants, we expressed roGFP2 reports in *nrf2b* heterozygous and homozygous mutant backgrounds and quantified ROS accumulations following varying durations of light stress (Fig. 4). Our results indicate that, during light stress, Nrf2b contributes to redox homeostasis in both rod and cone photoreceptors. In rods, H_2_O_2_ and E_GSH_ levels increased after 30 minutes of light stress and amplified at the 6 hour timepoint (Fig. 4B & D). In cones, significant increases were not observed in H_2_O_2_ and E_GSH_ levels until at least one hour of light stress exposure (Fig. 4A & C). These findings suggest that Nrf2b may have a greater role in maintaining redox homeostasis in cones, or that rods possibly engage compensatory antioxidant pathways. Characterization of Grx1-roGFP2 and roGFP2-Orp1 activity in both photoreceptor types provides a foundation for future studies on differential oxidative stress responses in rod and cones.

### Age-associated phenotypes in nrf2a and nrf2b mutant zebrafish

The redox biology field has proposed that age-associated neuronal functional decline is driven significantly by a progressive disruption of redox regulated signaling mechanisms (Sohal and Orr, 2012). Studies have shown that Nrf2’s signaling pathway directly plays a role in aging, with a decrease in Nrf2 expression in aged mammals, and age progression slowing when Nrf2 is activated (Zinovkin et al., 2022; Kubben et al., 2016; Schmidlin et al., 2019). Thus, without Nrf2, we expect there would be accelerated aging and degeneration within the retina, especially within the photoreceptors. To observe photoreceptors over time, we used Optical Coherence Tomography to image the photoreceptor layer (Fig. 5A-D). We determined that *nrf2b* and nrf2a/b double mutants exhibit elevated age-dependent photoreceptor degeneration, compared to *nrf2a* mutants and wild-type controls. In addition, double mutants exhibited RPE abnormalities characterized by aggregated, melanosome-rich regions (Fig. 5H). Studies suggest that, during cell stress, oxidative photoreceptor outer segment aggregates can accumulate in the basal region of the RPE during proteolytic stress and resist degradation (Keeling et al., 2020; Zanzottera et al., 2015; Datta et al., 2017; Doncheva et al., 2025). The Nrf2-ARE pathway is utilized in the RPE to help off-load ROS and provide antioxidants to photoreceptors and impaired Nrf2 activity may contribute to age-related degeneration in both cell types (Sachdeva et al., 2014; Gao and Talalay, 2004). Analysis of scRNA-seq data from Hoang et al. (2020) show that both *nrf2a* and *nrf2b* are expressed in adult rod and cone photoreceptors as well as RPE cells. Our studies indicate that while both factors contribute to oxidative stress responses in these cell types, Nrf2b has greater function in maintaining homeostasis with aging.

### Contribution of oxidative stress in pde6c pathology

Oxidative stress and Nrf2 pathway dysfunction, have been found as common features in retinal diseases, making Nrf2 a promising therapeutic target for retinal degeneration (Batliwala et al., 2017; Zhang et al., 2023, Ren and Léveillard., 2022; Wang et al., 2020; Wu et al., 2021, Bellezza, 2018, Nakagami et al., 2016). In rodent models, Nrf2 deficiency has been studied under the context of age-related macular degeneration and diabetic retinopathy (Zhao et al., 2011; Rowan et al., 2020; Richert et al., 2020; Xu et al., 2014). However, these studies have primarily focused on the RPE, with photoreceptor degeneration often considered secondary to RPE dysfunction. Despite previous work, structural differences between rodent and human retinas limit the ability of rodent models to recapitulate certain retinal diseases, including Usher syndrome and other forms of retinitis pigmentosa, hindering research into vision loss pathology (Brennenstuhl et al., 2015; El-Amraoui et al., 1996; Angueyra et al., 2018). The zebrafish model offers advantages over these constraints and enables research in understudied retinal degenerations.

While *pde6c* mutant models have been developed, the precise mechanism behind *pde6c*-associated photoreceptor degeneration has remained confounding (Chang et al., 2009; Stearns et al., 2007; Saade et al., 2013; Nishiwaki et al. 2008). For example, work from the Brockerhoff lab found that despite predictions, sustained elevated Ca2+ was not responsible for the photoreceptor degeneration in *pde6c* mutants (Ma et al., 2013). Thus, we applied the *nrf2b* mutant model and transgenic reporters to determine the role of oxidative stress in PDE6C pathology. By 6dpf, *pde6c* crispants exhibited photoreceptor cell loss, which was further increased in the *nrf2b* mutant background (Fig. 6A-B). In addition, there was an observed increase in H_2_O_2_ and E_GSH_ levels in cone photoreceptors in *nrf2b* mutant-*pde6c* crispant fish but not in rods (Fig. 6C). These results suggest that in *pde6c* deficient fish, cone photoreceptors experience *nrf2b*-dependent oxidative stress which leads to a higher susceptibility to degeneration and death.

Rod degeneration can indirectly promote cone death through disrupted oxygen consumption and redox homeostasis, resulting in oxidative stress in neighboring cone cells (Gallenga et al., 2021). In contrast, *pde6c* crispants did not show a reciprocal effect on rod redox state, suggesting that the “by-stander” degeneration of some rods with loss of *pde6c* is not caused by oxidative stress “spill-over”. Overall, these findings warrant further investigation into PDE6C-associated pathology and the potential of targeting oxidative stress to preserve cone photoreceptors. In summary, the mutant and transgenic lines described here, provide valuable tools to study photoreceptor biology and mechanisms of pathology using the zebrafish model.

## Author contributions

Conceptualization: B.A.L., E.M.C.; Methodology: A.R.S., E.M.C.; Investigation: A.R.S., B.A.L.; Writing - original draft: A.R.S., B.A.L.; Writing - review & editing: A.R.S, E.M.C., B.A.L.; Supervision: B.A.L.; Project administration: B.A.L.; Funding acquisition: B.A.L.

## Funding

This work was supported by grants from the National Institute of Health, National Eye Institute: 5T32 EYO14537-20 to support A.R.S. and R01EY037534 awarded to B.A.L.

## Acknowledgements

We thank Michael Cliff and Kylie Kroack for zebrafish husbandry, and the Moens Laboratory (Fred Hutchinson Cancer Research Center, Seattle, WA, USA) for sharing their *nrf2a^fh318^* mutant fish. In addition, we are grateful to Dr. Massimo M. Santoro for sharing their *kdrl:*roGFP2-Orp1 and *kdrl*:Grx1-roGFP2 plasmids. We appreciate the Biochemistry Department for allowing us to use the Nikon W1 spinning disk confocal (purchased via supplemental awards R01-GM067180, R01GM120735 and R35GM119544).

## Material and Methods

### Zebrafish Husbandry

All transgenic and mutant lines were generated and maintained in the ZDR genetic background. When possible and if otherwise not noted, wild-type siblings or cousins of each line were used as control groups. Zebrafish (Danio rerio) were maintained at 28.5°C on an Aquatic Habitats recirculating filtered water system (Aquatic Habitats, Apopka, FL) in reverse-osmosis purified water supplemented with Instant Ocean salts (60mg/l) on a 14 h light: 10 h dark lighting cycle and fed a standard diet. All animal husbandry and experiments were approved by the Institutional Animal Care and Use Committee of the Medical College of Wisconsin. For confocal microscopy experiments, the fish waster was supplemented with 0.003% phenylthiourea (PTU) beginning between 30 and 48 h post fertilization (hpf) to inhibit pigmentation.

### Generation of transgenic lines

Transposase mRNA (10 ng/uL) was injected with one of the plasmid DNA (10 ng/uL) listed in Table 1 to generate F0 transgenic lines. F0 fish were screened for reporter fluorescence in photoreceptors. Expressing F0 fish were raised to adulthood and outcrossed to establish F1 transgenic zebrafish with germline integration of the transgene. F1 transgenic larvae were raised to adulthood and outcrossed to wild-type zebrafish. Clutches with around 50% of F2 embryos with reporter expression were identified, suggesting a single active copy of the transgene, were used for subsequent analysis.

### CRISPR targeting of nrf2b and genotyping of nrf2a and nrf2b mutants

CRISPR-Cas9 genome-editing technology was used to generate mutants for the *nrf2b* gene in a WT-ZDR zebrafish background following a protocol previously described (Li et al., 2016). Two gRNAs were generated, targeting exon 2 and exon 4 of the *nrf2b* gene with the following sequence, GGAGCGCGAGATCTTTGA and GGAGCGCCACGTTATGCT respectively, was used to generate mutant founders (Varshney et al., 2013). 200 pg gRNA and 300 pg Cas9 mRNA were co-injected into the cell of single-cell zebrafish embryos and grown to adulthood. Adult founders (F0) were outcrossed and assessed for germline transmission. Progeny fish (F1) were grown to adulthood and genotyped by Sanger sequencing for mutations, in which the large deletion mutant was discovered. The *nrf2b* mutants were further outcrosses (F2) and then incrossed (F3) to obtain homozygous mutants. Genomic DNA was extracted from zebrafish tissue using a Puregene Core Kit (Qiagen, Germantown, MD). The genomic region containing the desired large deletion in *nrf2b* was amplified using primers external to each cut site. When detecting the presence of a *nrf2b* wild-type allele, different primers were used, with the forward primer being within the large deletion and the reverse primer being external to the cut site. The following primers were used for mutant allele PCR: F, 5’ -CCCTCTGTGTTTAGGCTGTG and R, 5’,- GTTACGAGGCAGCAGGTAAA and wildtype allele PCR: F, 5’-CTCTGAGCTGAACACATACACC and R, 5’-TGGGCGGCCATCTTATTT. To detect the point mutation (G1002t) within *nrf2a*, genomic DNA samples were sent to Functional Biosciences (Madison, WI) for sanger sequencing using the following primers: F, 5’ -TCTGCCCGTAGACGACTTTA and R, 5’,-CATCTCGAAGCATCCCGAAA.

### Gateway Cloning

For roGFP2 The pME’ roGFP2 entry clones were generated by amplifying the roGFP2 middle entry from pre-existing plasmids with primers (listed below) containing attB recombination sites and placed into a pME’ entry clone. Plasmids were generated using the three-part Gateway system (Thermo Fisher Scientific, Waltham, MA).

Specifically, the pME’ grx1-roGFP1 and roGFP2-Orp1 were individually recombined with a p5E’ gnat or rho promoters and p3E’ polyA tail. The destination vector (pDestTol2pA2) contained Tol-2-inverted repeats flaking the transgene construct, which were used to facilitate plasmid insertion into the zebrafish genome (Kwan et al., 2007). Expression plasmids were gnat:grx1-roGFP2-pA (8776 bp), rho:grx1-roGFP2-pA(6881 bp), gnat:roGFP2-Orp1-pA (8952 bp), and rho:roGFP2-Orp1-pA (6988 bp).

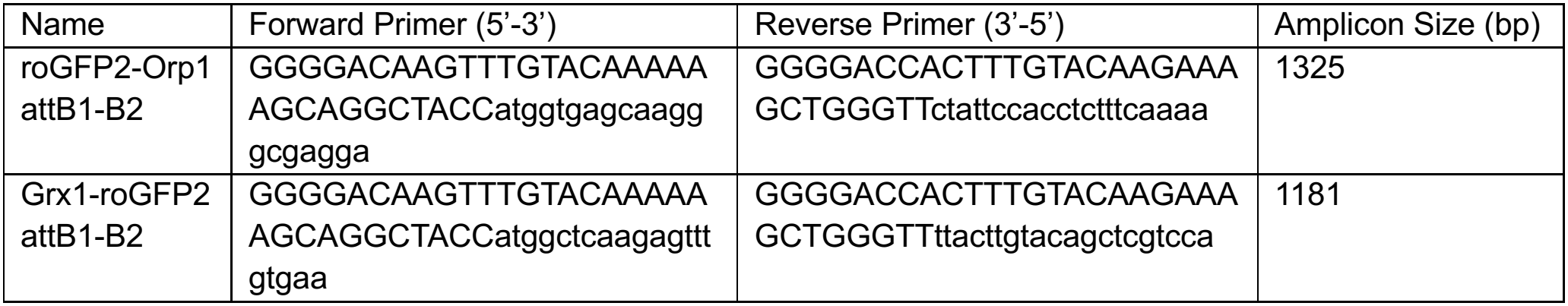

### Light Stress Assay (LSA)

Following fertilization, eggs were collected, and embryos were raised at 28 °C under standard laboratory conditions in the presence of 0.003% 1-phenyl-2-thiourea (PTU) to suppress melanin development. At 5 dpf, experimental groups are placed in a medium tank filled with 500mL of 0.003% PTU. The tank is encased in aluminum foil and PTU is replenished every 24 hours. For the light stress condition, fish were exposed to bright light exposure (3,500 lux at water surface) for three continuous days. As a control, some fish were kept in standard light conditions (14 hour light:10 hour dark cycles) and did not receive any additional, bright light. At 8dpf fish are then euthanized for further analysis. For the light stress assay on the roGFP2 transgenic fish, they were put in the same rearing and water conditions as listed previously, except light exposure was limited to 6 hours instead of multiple days due testing different levels of light intensity (3500, 5000 and 10000 lux).

### Immunohistochemistry

To prepare larvae for cryosections, animals were anesthetized with 0.016% tricaine methanesulfonate and fixed overnight at 4°C in 4% PFA. Following fixation, larvae were washed three times for 10 minutes with PBS. Larvae were subsequently stepped through a sucrose gradient and incubated in optimum cutting temperature (OCT) compound overnight. Following overnight incubation in OCT, animals were mounted in OCT, frozen on dry ice, and then stored in the -80°C until sectioned. Serial transverse sections were cut on a cryostat to a thickness of 14 µm and placed on slides (MAS coat; Matsunami Glass Ind. Ltd., Osaka, Japan) for immunohistochemistry. For staining, retinal cryosections were treated with PBST (PBS with 0.1% Triton 100) for one hour, followed by staining. For all staining, samples were counter stained with Hoechst (1:1000, ThermoFisher, 62249). Slides were cover-slipped with Vectashield (Vector Labs) and analyzed by confocal microscopy.

### Assessment of Cell Death

To evaluate susceptibility of photoreceptors to light stress, pyknotic nuclei and TUNEL positive cells in the outer nuclear layer (ONL) were quantified in wildtype and *nrf2* mutants (8dpf, n=15). TUNEL technique using the *in-situ* cell death detection kit, Roche (Millipore Sigma CA, USA), was performed according to the manufacturer’s instructions on cryosectioned samples. For staining, slides were incubated in PBST for one hour (PBS with 1% TritonX-100). Following PBST, the samples were incubated at 37 °C with the TUNEL reaction mixture (containing 5 μl of TdT + 45 μl of fluorescein conjugated dUTP) for two hours. Following incubation in TUNEL mixture, samples were washed for 30 minutes in 1X PBST. Slides were co-stained with Hoechst for 30 min, then washed 3 times for 10 min in PBST. Images were generated and TUNEL positive cell count was manually quantified and averaged across 3 sections in the central retina using ImageJ (Rasband, W.S. ImageJ, U.S. National Institutes of Health, MD USA).

### RNA Extraction, cDNA synthesis and qPCR

A qRT-PCR assay was used to measure three *nrf2* target genes, a glutamate-cysteine ligase (*gclc*), a NAD(P)H dehydrogenase (*nqo1*), and heme oxygenase-1 (*hmox1a*). Primer design and thermocycler protocol were emulated from Mills & Gallagher (2017). For mRNA isolation, samples were homogenized in Trizol (ThermoFisher, Waltham, MA) followed by mRNA extraction using Trizol-Chloroform treatment. The isolated aqueous phase from the resulting Trizol-Chloroform phase separation is transferred to a new tube and incubated with isopropanol and glycogen at room temperature for 10 minutes. Samples were centrifuged at 4°C for 10 minutes to pellet the precipitated RNA. Isolated RNA was washed with 75% Ethanol in DEPC-treated water. Following this wash, the pellet was briefly dried then resuspended in DEPC-treated water with a 10-minute incubation at 60⁰C. Resuspended RNA is then subjected to a DNAse I treatment, and concentration is quantified. cDNA was generated using the Superscript III First-Strand Synthesis System for RT-PCR Kit (Invitrogen, Waltham, MA) per manufacturer’s instructions and all qRT-PCR was performed on a CFX Connect Real-Time System (Bio-Rad, Hercules, CA) using SYBR Green Mastermix. qRT-PCR was performed on 3-5 biological replicates, and all biological replicates were run in duplicate for each transcript.

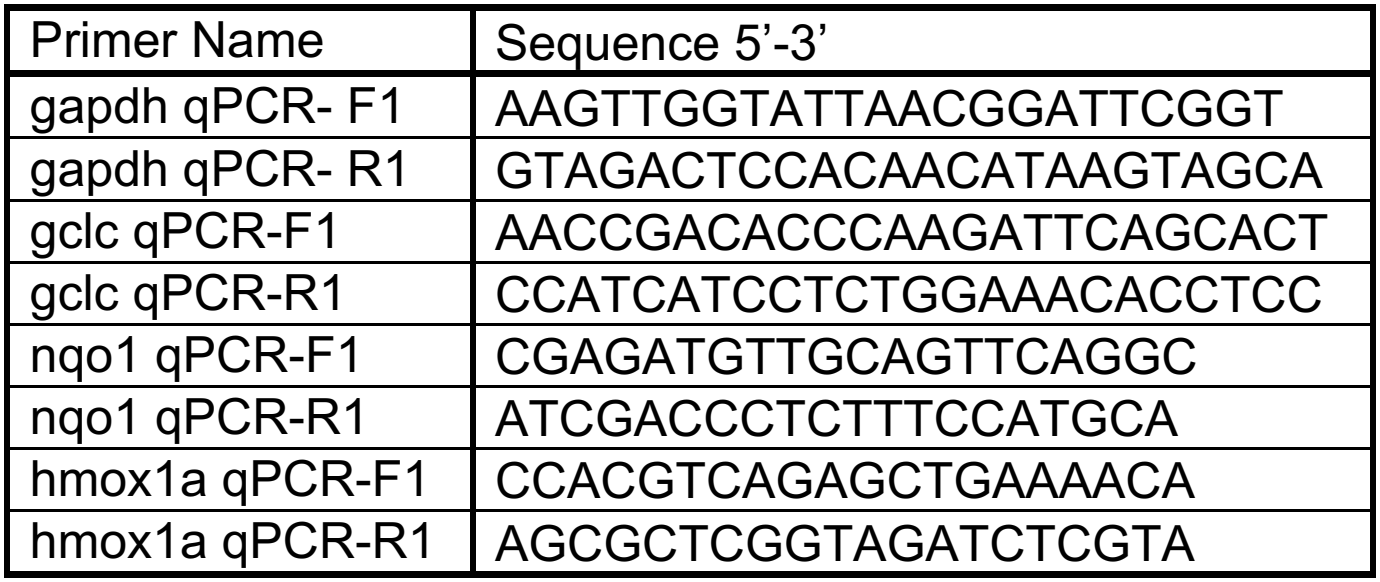

### Optical Coherence Tomography (SD-OCT) and Vornoi analysis

Zebrafish eyes were imaged using a Bioptigen Envisu R2200 SD-OCT imaging system, equipped with a 12 mm telecentric lens (Bioptigen, Morrisville, NC) using a Superlum Broadlighter T870 light source centered at 878.4 nm with a 186.3 nm band width (Superlum, Cork, Ireland). Volume scans were nominally 1.0 × 1.0 mm with isotropic sampling (500 A scans/B scan; 500 B scans). Raw OCT scans for retinal images were exported and processed using a custom OCT volume viewer (Java software, Oracle Corporation, Redwood Shores, CA), in which an adjustable contour is used to generate *en face* summed volume projection (SVP) images (Flatter et al., 2014; Scoles et al., 2016). For a given B-scan, 15 control points were added to the initial contour, where each control point is adjusted to follow the contour of the layer(s) of interest, in this case, the ONL. Using *en face* images of the UV cone mosaic, mosaic geometry was assessed from the resultant cone coordinates using a custom program as previously described (Cooper et al., 2016).

### Light microscopy Histology

Adult zebrafish eyes were fixed with 1.0% paraformaldehyde, 2.5% glutaraldehyde in 0.06-M cacodylate buffer (pH 7.4) overnight at 4°C. Post fixation, samples were washed in cacodylate buffer and post-fixed with 1% osmium tetroxide and then dehydrated by a series of methanol and acetonitrile washes. Eyes were infused with Epon 812 resin (Electron Microscopy Sciences, Hatfield, PA, USA) incubating with 1:1 acetonitrile:Epon for 1 hour, followed by an incubation in 100% Epon in a 37°C degree water bath, then 100% Epon in a 37°C heat block. Finally, the eyes were embedded in 100% Epon and hardened at 65°C for 24 hours. For light microscopy histology, 1-μm transverse serial sections through the center of the eye were cut via microtome and stained with Toluidine Blue. Light microscopy images were taken using a Nikon W1 spinning disk confocal using Nikon-Elements High Content Analysis software (Nikon, Tokyo, Japan).

### gRNA Design for pde6c crispants

Four gRNA were designed near the start codon of the *pde6c* gene (ENSDARG00000100397). The gRNA target with the asterisk was designed around the same region as the previously established *pde6c* mutant allele, pde6c^w59^, from the Brockerhoff lab (University of Washington). For generation of pde6c crispants, gRNAs (10 ng/ul) and Cas9 protein was co-injected into 1-to-4 cell zebrafish embryos from nrf2b +/- and nrf2b -/- fish. Surviving embryos alongside non-injected siblings were raised to 6dpf, trunk clipped for *nrf2b* genotyping and fixed in 4% PFA overnight in preparation for cryosectioning.

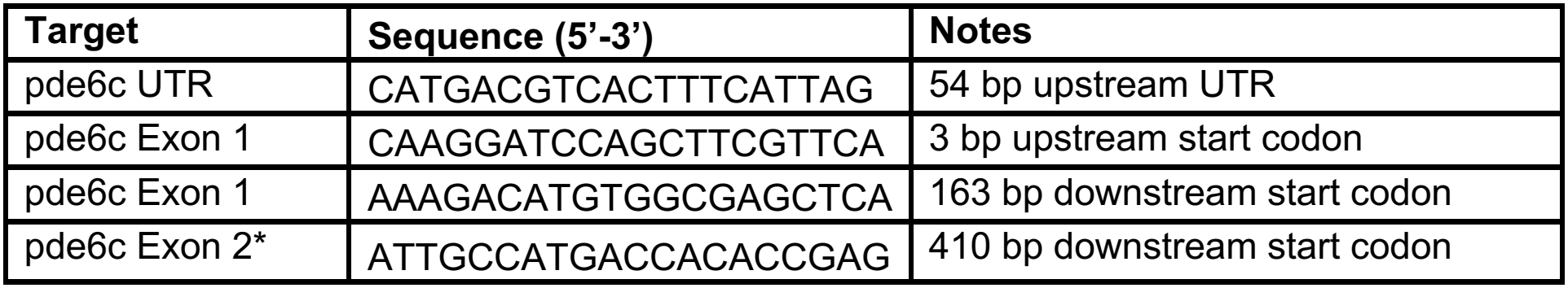

### roGFP2 Image Acquisition and Analysis

Confocal microscopy was performed using a Nikon W1 spinning disk confocal using Nikon-Elements High Content Analysis software (Nikon, Tokyo, Japan). For whole mount imaging, larvae were embedded in 1% low-melting agarose in glass-bottomed Petri dishes. RoGFP2 reporter activity was observed with a Nikon W1 spinning disk system using the Nikon High Resolution software at a 20× air, 0.3 NA objective (Nikon Instruments). In a reduced state, roGFP2 is deprotonated with an excitation maximum of 488nm^43^. Once oxidized, roGFP2 is protonated, conformationally changed and gains excitability at 408 nm. For imaging, fish were excited with 405 and 488 excitation sequentially and the corresponding emission was acquired with a 500 –520 band-pass filter. Twelve Z-stacks were acquired with 5 µm thickness and images were analyzed by ImageJ and a ROI was selected to ratiometrically measure roGFP2 via the two excitation maxima (405/488nm). Image processing and analysis protocols for roGFP2 reporters followed those seen in Weaver et al., 2018 and Terzi et al., 2021. For roGFP2 measurements, each data point represented the average of three ROI ratiometric values per zebrafish eye.

### Drug treatments

Prior to the experiment, the dish is filled with water as a control and imaged at the 0 minute timepoint. After taking the initial non-treated image, either H_2_O_2_ (20 mM) or Menadione (10 mM) were added and imaged again after 10 minutes of exposure. Then H_2_O_2_ is removed and 50 mM dithiothreitol (DTT) is added to once again be imaged 10 minutes later.

## Experimental design and Statistical Analysis

At least four eyes or more (see figure legends for more details on numbers of eyes/animals) were analyzed for each variable/experimental group. For immunostaining sections, three central retina sections were examined to ensure consistency across the tissue. For histological sections, three sections in the central and peripheral regions of the central retina (close to the optic nerve) were used for analysis. Details of what each dot represents in figures (number of eyes and individuals examined) can be found in the figure legends.

Image processing and analysis was completed on ImageJ (Rasband, W.S. ImageJ, U.S. National Institutes of Health, MD). Hoechst+ cells in the ONL were counted and area size was drawn manually across three consecutive confocal sections (14 µm) to generate an average cells/area per sample. Pyknotic nuclei and TUNEL+ cells were counted across three consecutive confocal sections using ImageJ cell counter function. Statistical tests and figures were generated using GraphPad Prism (GraphPad, La Jolla, CA). An unpaired, two-tailed t test was used to analyze graphs with two groups. For three or more groups, a one-way or two-way ANOVA was conducted with Tukey’s post-hoc analysis for pair-wise comparisons. All error bars represent S.E.M. Specific details on statistical tests can be found in the figure legends.

## Notes

### Competing Interest Statement

The authors have declared no competing interest.

