## Supplemental Figures S1-S3 for "Characterization and application of *nrf2* mutants and redox sensors to study oxidative stress in retinal photoreceptors"

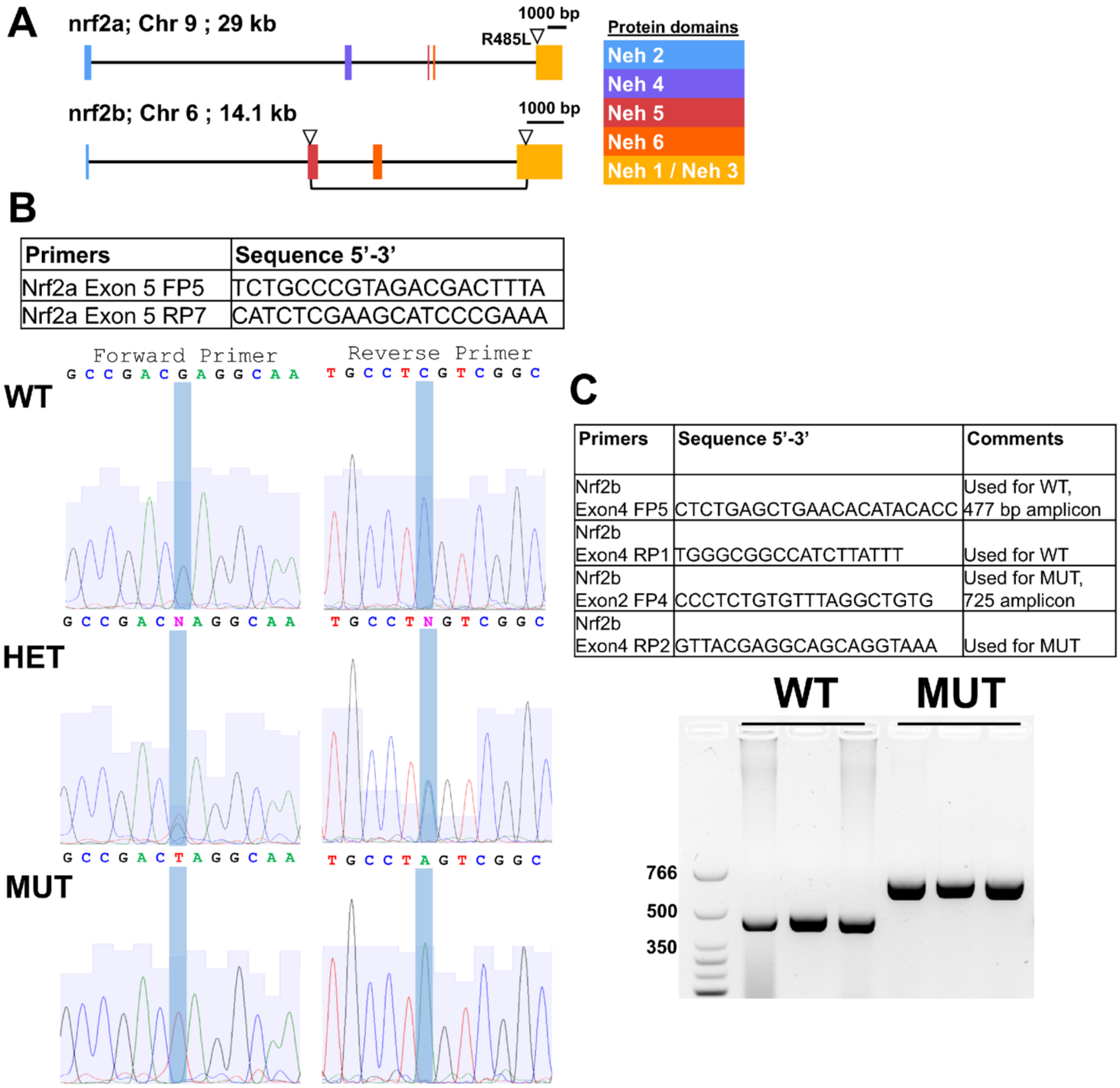



| Primers | Sequence 5’-3’ |
| --- | --- |
| Nrf2a Exon 5 FP5 | TCTGCCCGTAGACGACTTTA |
| Nrf2a Exon 5 RP7 | CATCTCGAAGCATCCCGAAA |



| Primers | Sequence 5’-3’ | Comments |
| --- | --- | --- |
| Nrf2b Exon4 FP5 | CTCTGAGCTGAACACATACACC | Used for WT, 477 bp amplicon |
| Nrf2b Exon4 RP1 | TGGGCGGCCATCTTATTT | Used for WT |
| Nrf2b Exon2 FP4 | CCCTCTGTGTTTAGGCTGTG | Used for MUT, 725 amplicon |
| Nrf2b Exon4 RP2 | GTTACGAGGCAGCAGGTAAA | Used for MUT |



***Supplemental Figure 1. Schematic of* nrf2 *genes and their corresponding protein domains.*** A) $nrf2a^{fh318}$ mutants have a missense point mutation (R485L) in exon 5. *Nrf2b* mutants have a 5.9 kb CRISPR deletion from exon 2 to 4. Both mutations result in a loss of function in DNA binding activity. Protein domains: Neh2: Redox-sensitive element; Neh3/4/5/6: Transactivation domains; Neh1: small Maf binding and DNA binding domain.

Total size: *nrf2a* = 29 kb; *nrf2b* = 14.1 kb. B) *nrf2a* genotyping via sequencing. Sanger sequencing highlighting wildtype, nrf2a heterozygous and homozygous mutant sequencing, highlighting around the G1002t point mutation. The table below lists the primers used for sequencing. C) *nrf2b* genotyping. Example of *nrf2b* wildtype and mutant allele PCR amplicons used on three different samples. List of primers used to genotype *nrf2b* fish is listed below.

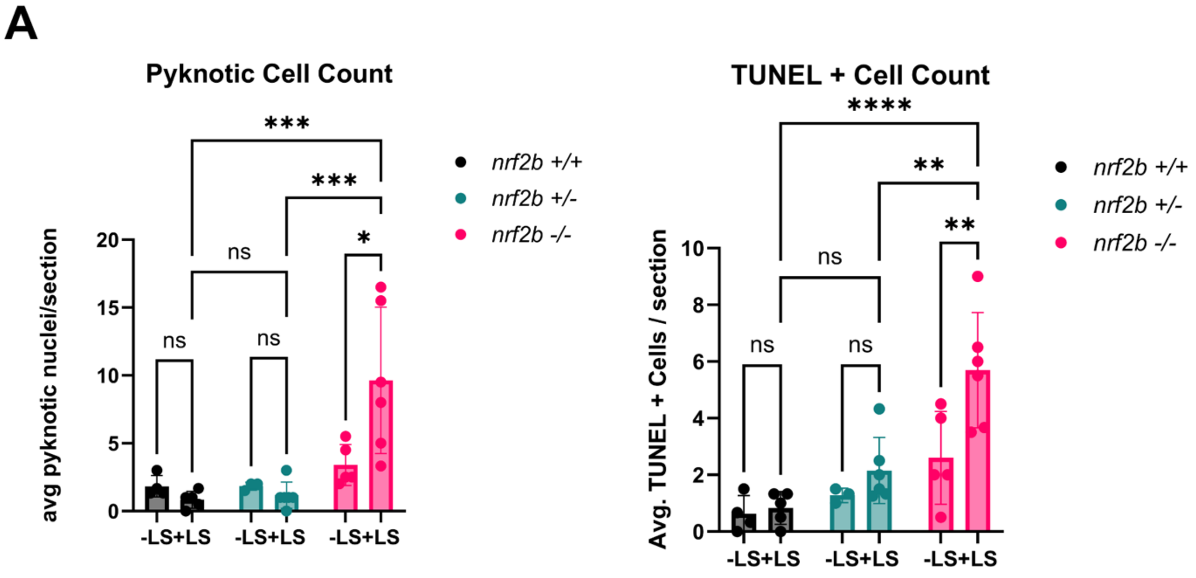



***Supplemental Figure 2. LSA on nrf2b heterozygous mutants.*** A) At 5 days post fertilization (dpf), fish were put in light stress (+LS) or normal light (-LS) conditions for 3 days. When exposed to light stress, *nrf2b* wildtype and heterozygous mutants displayed no significant increase in pyknotic and TUNEL positive cells compared to *nrf2b* homozygous mutants. Differences between experimental groups (n= 3-6) was tested for significance using two-way ANOVAs ($p < 0.05$).

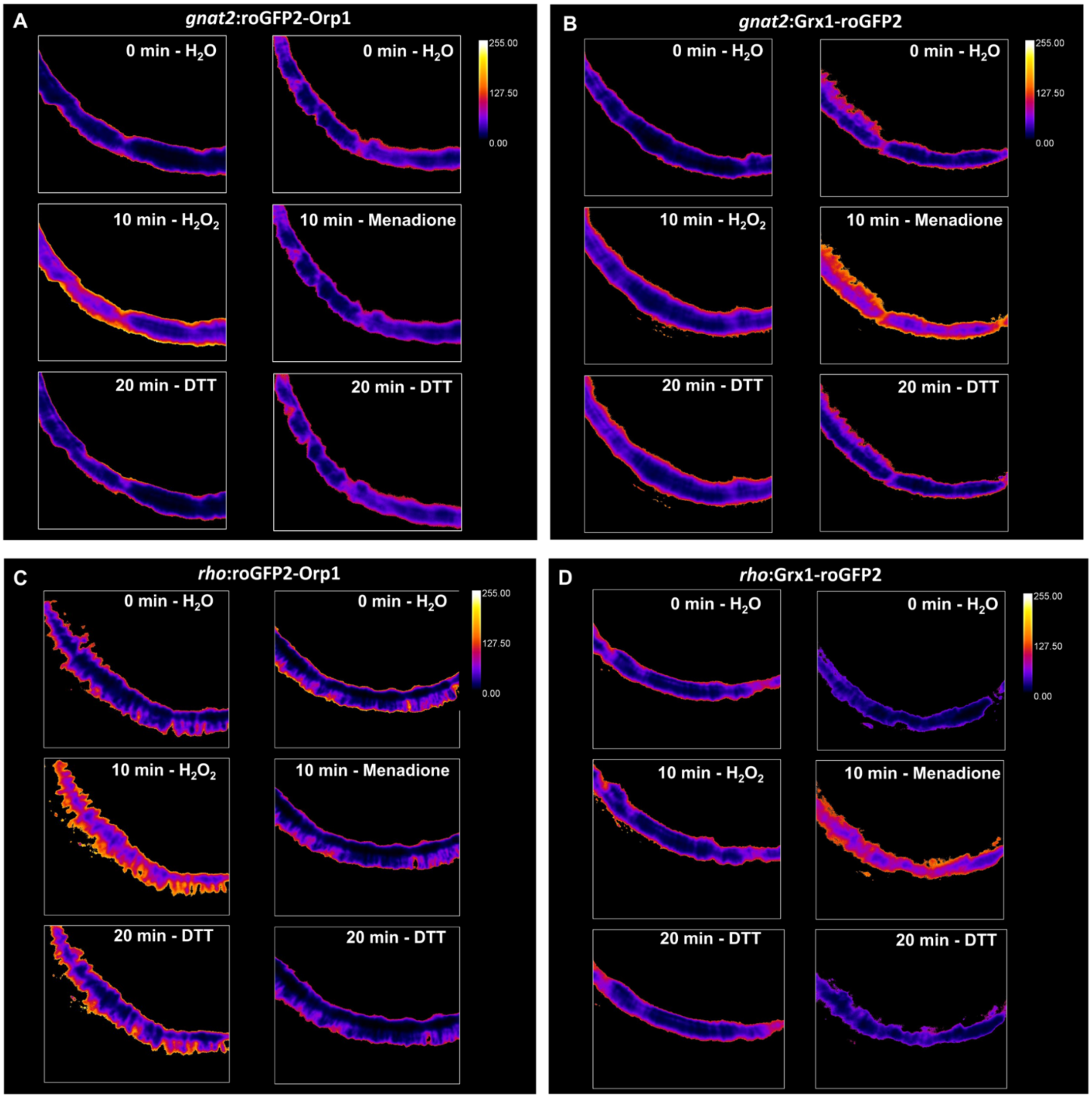



***Supplemental Figure 3. 405/488 ratiometric images of rod and cone photoreceptor roGFP2 reporters in response to oxidant treatments.*** Representative 405/488 ratio image of roGFP2 reporters before ($H_2O$) and after 10 minutes of $H_2O_2$ or Menadione treatment and then after 10 minutes of DTT treatment. A) Cone $H_2O_2$ reporter B) Cone $E_{GSH}$ reporter C) Rod $H_2O_2$ reporter D) Rod $E_{GSH}$ reporter
